# OmegaRNA: An RNA Language Model for MicroRNA Precursor Recognition Across Species and Families

**DOI:** 10.64898/2026.12.21.775736

**Authors:** Azadeh Rahimi, Elham Behnam, Shirin Talebniya, Pegah Bonehgazy, Farhad Rezazadeh

## Abstract

A microRNA precursor screen of a newly sequenced genome returns far more candidate hairpins than any laboratory can test, so what matters is not how many annotated loci a predictor recovers but how many distinct microRNA families reach its shortlist. Benchmarks score recall over loci, which a system can inflate by recognising a few very large families. We present OmegaRNA, an RNA language model pretrained on 48.0 million RNAcentral sequences to predict both masked nucleotides and the pairing state of every labelled position, and compare 21 systems on the 31,328 windows of pre-miRBench v4 under matched conditions. OmegaRNA-large, with 142.4 million parameters, is the only system ranked first on all three reported measures, with mean average precision 0.9658, recall across loci 92.03% and recall across families 88.05%. It exceeds every released predictor by at least 0.047 in mean average precision, each interval excluding zero, and leads where both the species and the families are withheld from training (0.9150 against 0.8818). On eight further species it leads in all five matched training pairs, by 0.0344 on average (95% interval 0.0234 to 0.0454). Its advantage lies in smaller families; excluding singletons, mean family recall is 84.01% against 75.51%. OmegaRNA-large therefore gives the best overall performance of the systems compared, and its clearest advantage falls where a screen is hardest, on species and families that supervised training never saw.

## I. Introduction

The animal microRNA repertoire comprises deeply conserved families, lineage-specific genes and paralogues accumulated through duplication, and the processing of a primary microRNA depends on the geometry of its stem–loop and on sequence features within and around the stem [1], [2]. Because many genomic regions fold into similar hairpins, telling precursor loci from the rest remains difficult, above all in species with little experimental characterisation.

Homology-based methods exploit conservation within a family [3]. Sequence classifiers are complementary when a candidate has no close annotated relative; convolutional and recurrent networks recognise precursor hairpins and their genomic context [4], [5], [6], [7], deep self-organising maps work against the extreme class imbalance of a genome-wide screen [8], and transformers learn directly from nucleotides [9]. RNA language models differ in how they carry structure. RNA-FM and RiNALMo learn from sequence alone [10], [11], ERNIE-RNA injects a pairing prior into self-attention [12], structRFM uses pairing information during masked language modelling [13], and UTR-LM adds secondary-structure and folding-energy prediction in messenger RNA 5^*′*^ untranslated regions [14]. OmegaRNA instead predicts the pairing state of every labelled position from a shared encoder, including positions whose nucleotides stay visible, with no pairing prior in the attention layers.

Two properties of an evaluation govern how a difference between such models should be read. First, withholding a species still lets its families occur in the training genomes, so recognising a conserved family in a new species and recognising a family absent from training are distinct problems; pre-miRBench separates them by crossing species and family holdouts [15], [16]. Second, families differ in size, so measures that weight every positive equally give a family of hundreds and a family of one very different influence, which matters most when only a few high-ranking predictions can be examined. We therefore ask how well an RNA language model recognises families absent from supervised training, whether the answer changes when the species is also absent, and how family size and screening budget affect recall. We compare four encoder ensembles with 17 released systems across the four pre-miRBench partitions, measure the contribution of exact sequence matches to training positives, and evaluate eight encoders on a separate task defined by agreement between human miRBase and MirGeneDB annotations [17], [18].

The contributions of this paper are as follows.

- **Fold-state pretraining**. We pretrain an RNA language model that predicts the pairing state of every labelled position alongside masked nucleotides, rather than at masked positions alone.
- **A matched comparison of 21 systems**. We score 21 systems on identical windows of pre-miRBench v4 under three measures, namely average precision, recall across loci and recall across families. OmegaRNA-large is the only system of the 21 that ranks first on all three measures.
- **External validation on species outside the benchmark**. We assemble a cohort of 1,837 windows from eight species whose families appear nowhere in pre-miRBench, fix the design before scoring, and find OmegaRNA-large ahead in all five matched training pairs, by 0.0344 on average (95% interval 0.0234 to 0.0454).
- **Loci and families rank systems differently**. We show that a predictor can lead on recall across loci by recovering a few very large families while recovering fewer families overall, and we quantify how that gap narrows as the candidate budget grows.

## II. Materials and Methods

### A. Pretraining corpus

We retained 48,041,402 of 48,053,536 records from RNAcentral release 28, comprising 41.3 billion nucleotides across 30 RNA types [19]. We excluded sequences shorter than 16 nucleotides or with more than 10% ambiguous bases. We sampled RNA types with probability proportional to the square root of the number of records of each type, then sampled records uniformly within type. We held out every record with a zero-based index divisible by 4,096. For microRNAs and their precursors we used the denser interval of 64 records. We assessed sequence overlap between this collection and the evaluation data using the 25-mer analysis below.

### B. OmegaRNA pretraining

We used complete sequences of up to 512 nucleotides and sampled a contiguous 512-nucleotide segment for longer inputs. We checked the dimensions in Fig. 1 against the archived OmegaRNA-large checkpoint and an instance of the base configuration. For the large model, the checkpoint records four data streams across two devices, each stream with a limit of 96,000 padded tokens per batch. This limit includes special tokens and padding.

**Fig. 1.**
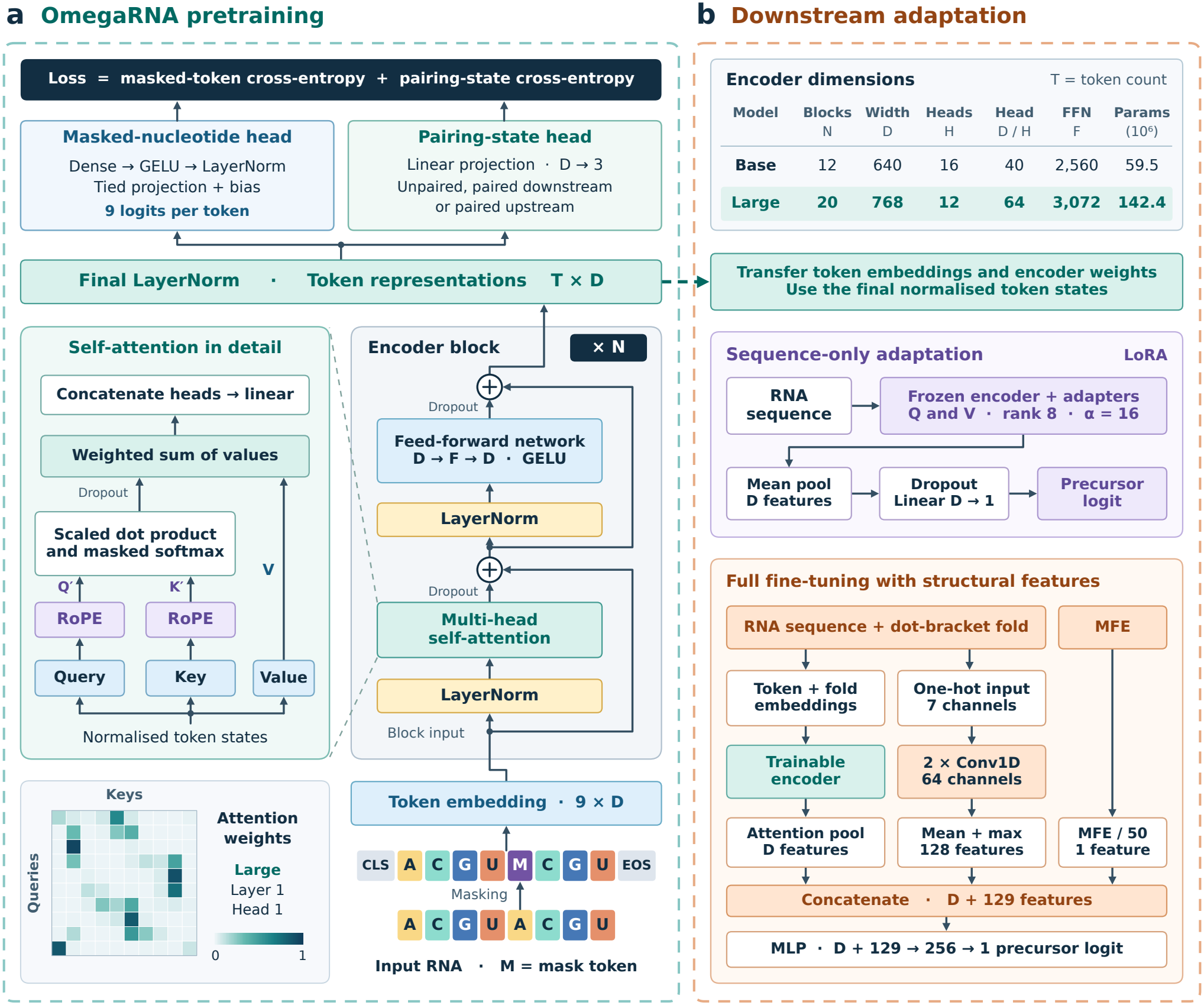
OmegaRNA architecture and the two adaptation protocols. **a**, Pretraining. A nine-token alphabet is embedded and passed through *N* pre-norm encoder blocks with rotary position embeddings applied to the query and key projections. The masked-token head applies a dense layer, GELU and layer normalisation before a biased output projection tied to the embedding weights. A separate linear head predicts the unpaired, downstream-paired and upstream-paired states. The objective is the unweighted sum of the two cross-entropies. Pairing targets are available for complete sequences up to 200 nucleotides. The inset shows the attention weights of layer 1, head 1 of the archived 200,000-step OmegaRNA-large model on the input ACGUACGU with position 5 masked. **b**, The two adaptation protocols used in the original ensembles. Sequence-only adaptation freezes the encoder and trains rank-eight adapters on the query and value projections, followed by mean pooling and a linear classifier. Full fine-tuning adds the release’s dot-bracket fold as a learned embedding, a two-layer convolutional branch over a seven-channel one-hot encoding of sequence and fold, and the scaled minimum free energy, concatenated into a multilayer classifier. M denotes millions of parameters. The heat map shows attention weights for one input. These weights do not estimate base-pairing probabilities.

OmegaRNA-large has 142,360,332 parameters in 20 pre-normalised transformer layers with rotary positions, 12 attention heads, hidden width 768 and feed-forward width 3,072. The vocabulary comprises A, C, G, U, an ambiguous base and four special tokens for padding, sequence start, sequence end and masking. The masked-token head applies a dense layer, a Gaussian error linear unit and layer normalisation, followed by a projection tied to the token embedding weights with a separate bias. A linear head predicts whether each base is unpaired or pairs upstream or downstream. We derived these labels from ViennaRNA 2.7.2 minimum-free-energy folds of complete sequences of at most 200 nucleotides without ambiguous bases [20]. The large model used a fold sampling fraction of 1.0 for eligible inputs. We averaged the nucleotide cross-entropy over masked nucleotide positions and the structure cross-entropy over all labelled positions. We summed the two means with equal weights when structure labels were available. The fold targets are computational predictions.

OmegaRNA-base has 59,502,732 parameters, 12 layers, width 640, 16 heads and feed-forward width 2,560. Both models completed 200,000 updates. OmegaRNA-base used 15% masking for the first 13,050 updates, with mask, random and unchanged replacements in proportions 0.8, 0.1 and 0.1. It subsequently used variable masking. For OmegaRNA-large the masking probability was sampled uniformly per sequence between 0.05 and 1 throughout training. Selected positions in this regime were replaced by the mask token. We used AdamW with 2,000 warm-up steps, a peak learning rate of 4 × 10^−4^, cosine decay to one tenth of the peak, weight decay 0.01 and bfloat16 computation. We used the step-200,000 checkpoints for the primary OmegaRNA comparisons.

### C. Benchmark partitions and prediction systems

Differences between systems are computed from unrounded scores, so they can differ in the last digit from the difference of the rounded values shown. We used the v4 release of pre-miRBench, with 94,347 windows of 200 nucleotides from 71 animal species. Training comprised 54,846 windows from 59 species and validation comprised 8,173 from 53 species. The release held out chicken, three *Drosophila* species and eight molluscs. We retained the published test partitions and labels. We matched the v4 results archive to the evaluation records by identifier and verified partition, species and label. We recomputed all 60 test AP values in the main benchmark table from the released predictions, plus four each for the separate pre-miRBench and MirMachine 2 combination and a per-position pairing baseline. We excluded series that changed the training sample or perturbed labels.

The benchmark authors trained the released systems. We did not refit them. The earlier v3 release [21] is analysed separately. UTR-LM [14] provided a precedent for the training objective. We restricted the encoder benchmark to general RNA models and excluded UTR-LM because its pretraining domain is the 5^*′*^ untranslated region of messenger RNA.

For sequence-only adaptation we inserted low-rank adapters of rank eight [22] with scaling parameter 16 into the query and value projections of every layer. We averaged final nucleotide representations and trained a linear head with the adapters at a learning rate of 3 × 10^−4^. The term sequence-only describes the supplied input. ERNIE-RNA still computes its intrinsic pairing prior.

For full tuning we updated the encoder at 5 × 10^−5^ and task parameters at 5 × 10^−4^. We added zero-initialised, trainable embeddings of the release’s dot-bracket symbols to the nucleotide embeddings. Attention pooling produced a weighted sum of the final nucleotide states. A parallel convolutional branch used four nucleotide and three structure channels. Two 64-channel convolutions of width nine, with dilations one and two, used Gaussian error linear units. We concatenated mean and maximum branch outputs, the attention-pooled vector and the release folding energy divided by 50. The classifier used a hidden layer of width 256 and a scalar output.

Both protocols used batches of 32, binary cross-entropy with positive weight three, AdamW, weight decay 0.01, head dropout 0.1, gradient norm clipping at one, bfloat16 and a cosine learning-rate schedule after 5% warm-up. We retained the epoch with highest validation AP over at most 20 epochs, stopping after five epochs without improvement. This analysis compares two protocols used during model development. Test summaries were available during development. The contrasts and sensitivity analyses are exploratory.

### D. Fine-tuning with an auxiliary localisation loss

For a further comparison we fixed the training and evaluation rules before starting ten new fits. The original v4 test results were already known. We converted training coordinates to strand-aware positions within each 200-base window and verified the extracted sequence against all 4,986 positive annotations. The token target was one within the precursor and zero elsewhere, including all positions in negative training windows. We concatenated each nucleotide state with the corresponding convolutional features and applied a 128-unit hidden layer with a Gaussian error linear unit and a scalar output. We added 0.3 times the token binary cross-entropy, with positive weight ten, to the window loss. Only the window classifier supplied ranking scores.

We updated both encoders end to end using the learning rates and optimisation schedule of full tuning, batches of 128, six epochs, head dropout 0.1 and no encoder dropout. We seeded task initialisation and shuffling for each of five identifiers (20261219–20261223). We retained the earliest epoch attaining the highest validation AP for each fit. The primary comparison for this experiment was the mean paired difference in individual four-test AP. We resampled the five seed pairs and species in 2,000 draws as described below. For the exploratory 20-fit comparisons we resampled these five identifiers as a separate block alongside the two earlier blocks.

## III. Results

OmegaRNA-large achieved the highest average precision (AP) among 21 systems when both species and microRNA families were absent from supervised training. When only families were held out, ERNIE-RNA ranked first. Neither test contained an exact sequence match under our 22-base rule.

### A. Joint prediction of nucleotide identity and pairing state

OmegaRNA learns two properties of an RNA sequence from a shared representation (Fig. 1a). The nucleotide head reconstructs masked bases. The pairing head predicts whether each nucleotide pairs upstream, pairs downstream or remains unpaired. We derive these targets from predicted minimum-free-energy folds of complete RNAs of up to 200 nucleotides. Longer sequences contribute to the nucleotide objective. The three-state representation encodes the direction of pairing but does not identify the pairing partner.

We train OmegaRNA-base and OmegaRNA-large on a corpus of 48.0 million RNAcentral records [19]. The models contain 59.5 million and 142.4 million parameters, respectively. They differ in depth, width and masking history (Methods). To compare downstream adaptation, we use either low-rank adapters of rank eight with a linear classifier or full fine-tuning with predicted secondary structure, folding energy and a convolutional branch (Fig. 1b). We evaluate OmegaRNA-large and ERNIE-RNA (85.7 million parameters) under both protocols, OmegaRNA-base under full fine-tuning and RiNALMo giga (650.9 million parameters) with adapters.

Tests 1 and 2 contain species represented during supervised training, whereas tests 3 and 4 contain 12 held-out species. Families occur in training for tests 1 and 3 and are withheld for tests 2 and 4. We calculate AP within each test and give each test equal weight in the mean.

### B. OmegaRNA-large ranks first when both species and families are held out

The 4,576 windows in test 4 included 416 precursors from 202 families. OmegaRNA-large achieved an AP of 0.9150, followed by OmegaRNA-base at 0.9058 and ERNIE-RNA at 0.8818 (Fig. 2a and Table I). We highlighted test 4 after examining all four tests. The difference of 0.0331 between OmegaRNA-large and ERNIE-RNA had a pointwise 95% interval of 0.0085 to 0.0581. After adjustment for ten comparisons, the interval extended from −0.0036 to 0.0702.

**Fig. 2.**
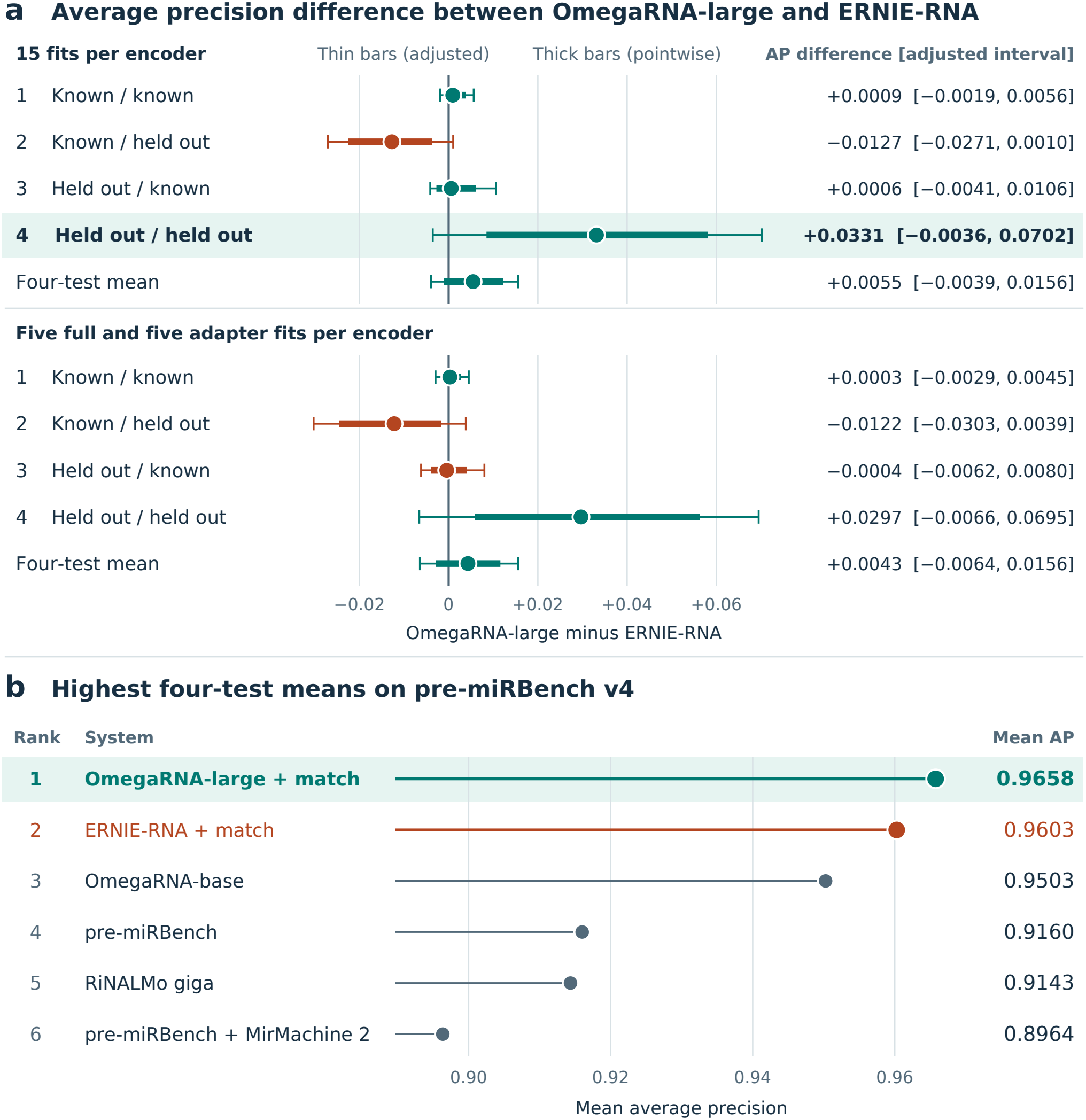
Species and family holdouts change the ranking of precursor predictors. **a**, Average precision (AP) differences between OmegaRNA-large and ERNIE-RNA. Test labels give species status followed by family status in supervised training. Points show observed differences. Thick bars show pointwise 95% intervals from 20,000 paired species and seed draws. Thin bars and brackets show Bonferroni intervals for all ten comparisons at a nominal familywise confidence level of 95%. Both encoders use the same 22-base matching rule, which had no effect on tests 2 and 4. **b**, Six highest four-test means among 21 systems. Each test receives equal weight.

**TABLE I.**
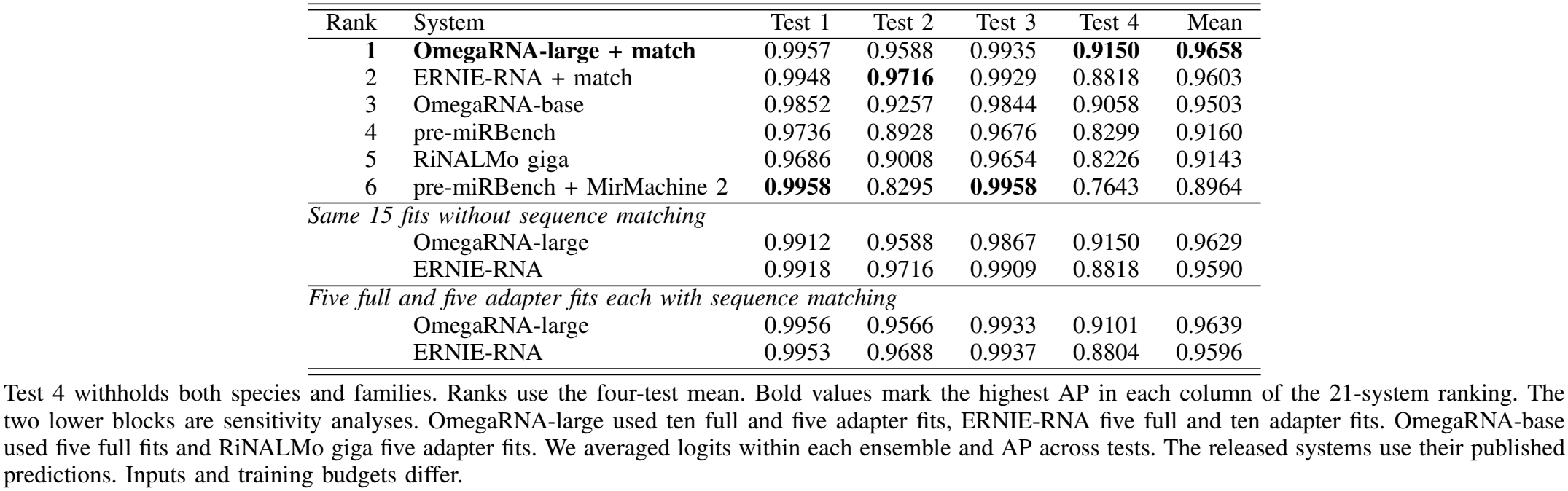
Average precision by holdout and effect of sequence matching.

| Rank | System | Test 1 | Test 2 | Test 3 | Test 4 | Mean |
|---|---|---|---|---|---|---|
| **1** | **OmegaRNA-large + match** | 0.9957 | 0.9588 | 0.9935 | **0.9150** | **0.9658** |
| 2 | ERNIE-RNA + match | 0.9948 | **0.9716** | 0.9929 | 0.8818 | 0.9603 |
| 3 | OmegaRNA-base | 0.9852 | 0.9257 | 0.9844 | 0.9058 | 0.9503 |
| 4 | pre-miRBench | 0.9736 | 0.8928 | 0.9676 | 0.8299 | 0.9160 |
| 5 | RiNALMo giga | 0.9686 | 0.9008 | 0.9654 | 0.8226 | 0.9143 |
| 6 | pre-miRBench + MirMachine 2 | **0.9958** | 0.8295 | **0.9958** | 0.7643 | 0.8964 |
| *Same 15 fits without sequence matching* |  |  |  |  |  |  |
|  | OmegaRNA-large | 0.9912 | 0.9588 | 0.9867 | 0.9150 | 0.9629 |
|  | ERNIE-RNA | 0.9918 | 0.9716 | 0.9909 | 0.8818 | 0.9590 |
| *Five full and five adapter fits each with sequence matching* |  |  |  |  |  |  |
|  | OmegaRNA-large | 0.9956 | 0.9566 | 0.9933 | 0.9101 | 0.9639 |
|  | ERNIE-RNA | 0.9953 | 0.9688 | 0.9937 | 0.8804 | 0.9596 |

Test 4 withholds both species and families. Ranks use the four-test mean. Bold values mark the highest AP in each column of the 21-system ranking. The two lower blocks are sensitivity analyses. OmegaRNA-large used ten full and five adapter fits, ERNIE-RNA five full and ten adapter fits. OmegaRNA-base used five full fits and RiNALMo giga five adapter fits. We averaged logits within each ensemble and AP across tests. The released systems use their published predictions. Inputs and training budgets differ.

OmegaRNA-large combined ten fully tuned models with five adapter fits, whereas ERNIE-RNA combined five fully tuned models with ten adapter fits. With five fits of each type per encoder, AP on test 4 was 0.9101 and 0.8804, respectively (difference 0.0297, adjusted interval −0.0066 to 0.0695). In familiar species with held-out families (test 2), ERNIE-RNA ranked first. Its 15-fit ensemble exceeded OmegaRNA-large by 0.0127 (adjusted interval −0.0010 to 0.0271).

Across the four tests, we compared one ensemble per local encoder with 17 predictors from the v4 release (Fig. 2b). For OmegaRNA-large and ERNIE-RNA, we increased the score of a window once if its central 100 bases shared a contiguous 22-base segment with the central 100 bases of a positive training window. No validation or test sequence entered the index. With matching, OmegaRNA-large ranked first by mean AP (0.9658), followed by ERNIE-RNA (0.9603). The difference was 0.0055 (adjusted interval −0.0039 to 0.0156). The strongest released predictor, pre-miRBench, scored 0.9160. Its combination with MirMachine 2 led tests 1 and 3.

### C. Sequence matching improves recognition of familiar families

The search identified 646 of 787 positives on test 1 and 519 of 763 on test 3. No negative window matched. Neither held-out family test contained a match, so their rankings were unchanged. Matching raised the OmegaRNA-large mean from 0.9629 to 0.9658 (difference 0.0028, 95% interval 0.0017 to 0.0052) and the ERNIE-RNA mean from 0.9590 to 0.9603 (difference 0.0012, 0.0008 to 0.0025). Differences use unrounded scores.

With equal numbers of full and adapter fits for both encoders, OmegaRNA-large retained the higher mean (0.9639 versus 0.9596, difference 0.0043, adjusted interval −0.0064 to 0.0156). A post hoc comparison of OmegaRNA-large with matching against ERNIE-RNA without matching gave a larger difference of 0.0067 (0.0003 to 0.0145). Only OmegaRNA-large had access to the index in this comparison. All analyses were exploratory and reused test partitions examined during development.

### D. Individual fits and released predictors

The released MirMachine 2 homology model scores 0.968 and 0.953 on the two tests with represented families. For held-out families, AP falls to 0.098 and 0.093, close to the positive fraction of 0.091. Across the six specialist neural predictors retrained by the benchmark authors, mean AP ranges from 0.689 for DeepMir to 0.859 for mirDNN.

Across ten full fine-tuning runs, OmegaRNA-large achieves a mean AP of 0.9339 on the four tests, with a 95% interval across fits of 0.9266 to 0.9411. Every run exceeds the released pre-miRBench reference score of 0.9160. The mean difference is 0.0179 (95% interval across fits, 0.0106 to 0.0251), conditional on the fixed reference predictions. ERNIE-RNA under sequence-only adaptation, repeated over the same ten seeds, reaches 0.9333 (0.9294 to 0.9372). The seed-matched difference between the two is 0.0005 (95% interval, −0.0065 to 0.0075). For the initial five fully tuned OmegaRNA-large runs versus the reference, resampling species at fixed scores gives a 95% interval of 0.0110 to 0.0242. The mean advantage ranges from 0.0068 in test 3 to 0.0302 in test 4.

Across the five shared runs under sequence-only adaptation, ERNIE-RNA achieves mean AP of 0.9333 and OmegaRNA-large achieves 0.9115. The difference (OmegaRNA-large minus ERNIE-RNA) is negative in all five run pairs (mean −0.0218, 95% interval across runs −0.0378 to −0.0059). The largest difference occurs for withheld families in represented species, where ERNIE-RNA scores 0.9599 and OmegaRNA-large scores 0.8996.

Full fine-tuning changes the relative performance of the two models. Full tuning increases mean AP for OmegaRNA-large and reduces it to 0.9197 for ERNIE-RNA. The difference between OmegaRNA-large and ERNIE-RNA is positive in four of five pairs but varies substantially across runs (mean +0.0136, 95% interval −0.0152 to +0.0425). Omitting the pair with the largest difference reduces the mean to +0.0043. The change in the between-model difference across protocols is +0.0354 (+0.0011 to +0.0698). Approximately half of this change originates in test 2.

Across these five runs, the best observed protocols for the two encoders yield the same four-test mean to four decimal places. They differ in which partitions account for that performance. On the joint species and family holdout, fully tuned OmegaRNA-large reaches 0.8601 and the ERNIE-RNA adapter reaches 0.8272. The ERNIE-RNA adapter has higher AP in test 2.

Across the same five runs, fully tuned OmegaRNA-base achieves a four-test mean AP of 0.9239. The paired difference between OmegaRNA-large and OmegaRNA-base is 0.0094 (95% interval, −0.0121 to 0.0310). Their scores on the joint holdout are 0.8601 and 0.8599, respectively.

### E. OmegaRNA-large leads on mean recall across both loci and families

A model can recover many positive loci by recognising a few large families. In test 2, Let-7, Mir-34 and Mir-96 account for 534 of 882 positives. To evaluate how broadly each system recovered families, we retained as many candidates as there were positive windows in each test. We calculated the fraction of positive windows recovered, then averaged recall within families, giving each family equal weight.

Across the four tests, OmegaRNA-large with matching had the highest mean recall by locus (92.03%) and by family (88.05%) among the 21 systems (Fig. 3). ERNIE-RNA with matching ranked second by locus (91.53%). OmegaRNA-base ranked second by family (86.06%). OmegaRNA-large ranked first by family on tests 1, 2 and 4. The combination of pre-miRBench and MirMachine 2 led on test 3.

**Fig. 3.**
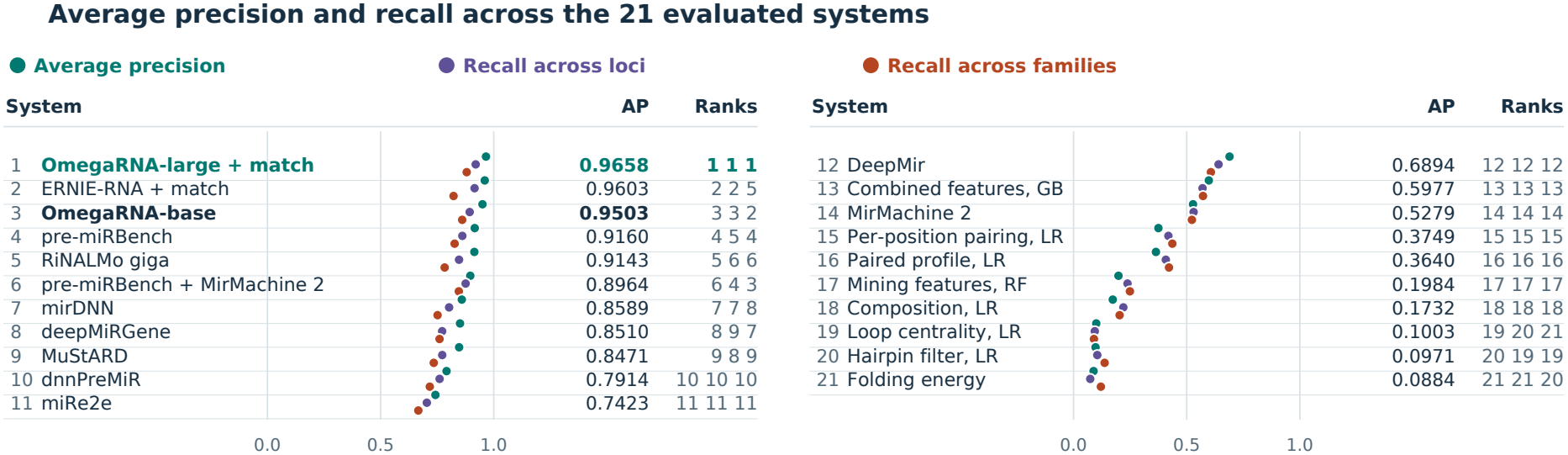
All 21 systems on pre-miRBench v4, ordered by four-test mean average precision. Each test contributes equally to the mean. Recall is measured at a budget of one candidate per annotated positive in each test and averaged over loci or over families. OmegaRNA-large with sequence matching (teal) is the only system that ranks first on all three measures; OmegaRNA-base is shown in a darker grey than the remaining systems. LR denotes logistic regression, GB gradient boosting and RF a random forest.

On test 2, ERNIE-RNA recovered more positive windows than OmegaRNA-large among the top 882 candidates (804 versus 787). Weighting each of the 56 families equally reversed the order. OmegaRNA-large reached 80.15% mean family recall and ERNIE-RNA reached 62.79%, a difference of 17.35 percentage points (95% interval, 8.76 to 26.83). On test 4, the corresponding values were 81.44% and 76.50% (difference 4.94 points, 0.86 to 9.08). Neither test contained a sequence match. The reversal follows from which families each system recovered. Let-7, Mir-34 and Mir-96 hold 534 of the 882 positives in test 2, and ERNIE-RNA recovered more of all three, with 242 of 246 Let-7 windows against 225, 143 of 146 Mir-34 against 128, and 129 of 142 Mir-96 against 128. Across the remaining 53 families, which hold the other 348 positives, the ordering reverses and OmegaRNA-large recovered 306 against 290. Excluding the 24 singleton families, mean recall over the remaining 32 is 84.01% for OmegaRNA-large and 75.51% for ERNIE-RNA, a difference of 8.49 points.

### F. Combining full and adapter fits improves precursor ranking

All 188 validation families occur in training. For both encoders full tuning yielded higher validation AP than sequence adapters, yet the ERNIE-RNA adapters gave higher four-test mean AP than full tuning. We compared two ways of combining the original fits before sequence matching.

We first gave each protocol half the weight, averaging raw classifier outputs (logits) within each protocol. Across the original 15 fits per encoder, OmegaRNA-large scored 0.9627 and ERNIE-RNA scored 0.9590. Giving each fit equal weight raised the four-test mean AP to 0.9629 for OmegaRNA-large. This exceeded the best released comparator by 0.0469 (95% interval resampling species and training runs, 0.0373 to 0.0533). ERNIE-RNA reached 0.9590 under the same rule. The difference of 0.0039 had a 95% interval of −0.0031 to 0.0111.

Before sequence matching, ERNIE-RNA led on tests 1–3. The advantage of OmegaRNA-large on test 4 accounted for its higher four-test mean. With five full and five adapter fits per encoder, the four-test difference without matching was 0.0024 (95% interval, −0.0055 to 0.0099).

### G. Effect of averaging and adaptation protocol

For the same ten fully tuned OmegaRNA-large fits, averaging logits yielded 0.9610 compared with 0.9561 for averaging probabilities. Adding the five adapter fits with equal weight per fit raised the logit average to 0.9629. The original ten-fit probability ensembles scored 0.9561 for fully tuned OmegaRNA-large and 0.9482 for ERNIE-RNA adapters. Their difference of 0.0079 had a species-only interval of 0.0005 to 0.0149 and a joint species and run interval of −0.0042 to 0.0157. These ensembles differ in access to predicted structure.

The ten-fit OmegaRNA-large probability ensemble exceeded the eight neural or homology predictors in the main release table by 0.0401 to 0.4282.

Under full fine-tuning with five probability-averaged runs per ensemble, OmegaRNA-large exceeded ERNIE-RNA by 0.0079 (95% interval, 0.0016 to 0.0140 over 1,000 paired, class-stratified window resamples). The ordering varied by test. ERNIE-RNA led by 0.0060 in test 3 (0.0018 to 0.0109), whereas OmegaRNA-large led by 0.0379 in test 4 (0.0159 to 0.0610). On test 4 the five-run OmegaRNA-base ensemble scored 0.8991, compared with 0.8895 for the five-run OmegaRNA-large ensemble and 0.9013 for its ten-run extension.

Using the same sequence-only protocol and nominal run identifiers, RiNALMo giga achieves a mean AP of 0.8321 (95% interval across fits, 0.7389 to 0.9253). Two fits score 0.7479 and 0.7521, and the other three range from 0.8821 to 0.8904. All five enter the analysis. OmegaRNA-large exceeds RiNALMo giga by 0.0794 on average under this protocol (−0.0129 to 0.1717). The estimated differences are 0.0833 (0.0008 to 0.1657) in test 2 and 0.1085 (0.0170 to 0.2000) in test 4. These exploratory intervals are unadjusted for multiple comparisons. We used shared learning rates within each protocol, so the comparison does not estimate the performance attainable after separate optimisation for each encoder.

In a separate analysis of the earlier v3 release, we compare sequence adapters across five runs per encoder. OmegaRNA-large reaches mean AP of 0.9045, compared with 0.8524 for RiNALMo giga and 0.8622 for OmegaRNA-base. This release holds out four species and contains 25,025 test windows. We therefore interpret the v3 results within that release.

Species resampling at fixed predictions gives a 95% interval of 0.0069 to 0.0191 for the full-protocol mean AP difference between OmegaRNA-large and ERNIE-RNA. This interval is narrower than the interval obtained by varying the training run.

We also examine possible sequence exposure. All overlapping 25-mers occur in the filtered OmegaRNA source corpus for 34 of 416 positives and 71 of 4,160 negatives in test 4. After removing these windows, the mean AP difference is 0.0575, compared with 0.0525 before filtering.

### H. Fine-tuning with precursor boundaries favours ERNIE-RNA

We next asked whether the ensemble ranking would persist after both encoders learned to locate the precursor within each training window. We trained each encoder from its original pretrained checkpoint with a common classifier and an auxiliary loss on the annotated precursor span. Neither model received boundary annotations at inference. The five new seed pairs used identical training examples, batch order and optimisation settings.

ERNIE-RNA led on the four-test mean in all five pairs. Average precision across individual runs was 0.9215 for OmegaRNA-large and 0.9396 for ERNIE-RNA. The paired difference was −0.0181 (95% interval resampling species and runs, −0.0286 to −0.0090). The largest gap occurred on test 2, where ERNIE-RNA led by 0.0496. On test 4 the difference was 0.0044 (−0.0355 to 0.0357). The five-fit logit ensembles scored 0.9433 and 0.9516, respectively.

In a post hoc analysis we combined all 20 fits of each encoder with equal logit weights. The four-test difference was 0.0031 (0.9621 versus 0.9590, 95% interval for the difference −0.0038 to 0.0090). OmegaRNA-large retained an advantage on test 4 (0.9128 versus 0.8817, difference 0.0311, 0.0065 to 0.0544). These ensembles reuse the original 15 fits per encoder.

### I. Fine-tuning on shorter windows with predicted pairing partners

We trained both encoders on shifted 112-base windows with a classifier that compares each nucleotide with its predicted pairing partner. Across four further pairs of end-to-end fits, OmegaRNA-large averaged 0.9195 and ERNIE-RNA averaged 0.9285. ERNIE-RNA led in each pair. The difference was −0.0090 (95% interval, −0.0186 to 0.0004).

We next assess how well eight encoders distinguish curated annotations among 1,861 human miRBase hairpins (Table II). Of these, 510 overlap curated MirGeneDB loci or satisfy a sequence-containment criterion. The 1,351 unmatched hairpins form a heterogeneous comparison class. We partition the catalogue into five folds, keeping related hairpins together in 1,375 groups.

**TABLE II.** Human catalogue classification with frozen and adapted RNA encoders.

| Encoder | M | Frozen AUROC | Frozen AP | LoRA AUROC | LoRA AP |
|---|---|---|---|---|---|
| RNA-FM | 99.5 | 0.7888 | 0.6304 | 0.8302 | 0.6709 |
| structRFM | 86.1 | 0.7635 | 0.4848 | 0.8491 | 0.7073 |
| RiNALMo micro | 33.5 | 0.7746 | 0.5425 | 0.7409 | 0.4796 |
| RiNALMo mega | 148.1 | 0.8129 | 0.5626 | 0.8439 | 0.6947 |
| RiNALMo giga | 650.9 | 0.8206 | 0.6112 | 0.8757 | 0.7610 |
| OmegaRNA-base | 59.5 | 0.8629 | 0.7249 | 0.8826 | 0.7900 |
| OmegaRNA-large | 142.4 | 0.8870 | 0.7916 | 0.8942 | 0.8125 |
| ERNIE-RNA | 85.7 | 0.8905 | 0.8343 | 0.9218 | 0.8680 |

M denotes pretrained parameters in millions. Frozen probes use a logistic classifier. Low-rank adaptation (LoRA) uses rank-eight adapters and a linear classifier. Each entry is calculated from the 1,861 out-of-fold predictions in one five-fold evaluation at the common seed of 20261111. Values use archived scores rounded to four decimal places. AUROC, area under the receiver operating characteristic curve. AP, average precision.

Among the four conventional scores in Table III, the number of structural criteria met by the annotated hairpin and mature product yields the highest area under the receiver operating characteristic curve (AUROC, 0.7545). A classifier using nucleotide composition and length reaches 0.6682. With frozen encoders, AUROC ranges from 0.7635 for structRFM to 0.8905 for ERNIE-RNA. At a common training seed, low-rank adaptation increases AUROC for seven of the eight encoders. The increase is largest for structRFM, from 0.7635 to 0.8491. For RiNALMo micro, AUROC decreases from 0.7746 to 0.7409 (Table II). In the common-seed comparison, the AUROC difference between adapted OmegaRNA-large and structRFM is 0.0450 (95% group interval 0.0219 to 0.0664). The difference from RiNALMo giga is 0.0185 (−0.0076 to 0.0410).

**TABLE III.**
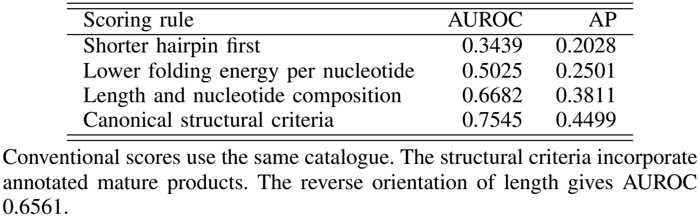
Conventional scoring rules on the same human catalogue.

For four encoders with 11 repetitions of the same five-fold split, mean AUROC is 0.9193 for ERNIE-RNA, 0.8904 for OmegaRNA-large, 0.8847 for OmegaRNA-base and 0.8739 for RiNALMo giga. The paired difference between OmegaRNA-large and ERNIE-RNA is −0.0289 (95% group bootstrap interval −0.0542 to −0.0082). Restricting the comparison to 12,739 pairs of equal length preserves the lead of ERNIE-RNA. Complete 25-mer coverage occurs in 1,857 of the 1,861 hairpins, limiting inference about transfer to sequences absent from the source corpus.

After evaluating adapters, we repeated human catalogue classification with full encoder fine-tuning on the same five folds, restoring the pretrained encoder before each fold. Across 11 repetitions, mean AUROC was 0.8842 for OmegaRNA-large and 0.8907 for ERNIE-RNA. The mean paired difference in favour of ERNIE-RNA was 0.0065 (95% interval across repetitions, 0.0013 to 0.0116). The interval obtained by resampling catalogue groups at fixed predictions was −0.0071 to 0.0196. The two intervals quantify different sources of variability.

### J. Generalisation to 12 species withheld from supervised training

Pooling tests 3 and 4 within species, the OmegaRNA-large ensemble with matching had the highest observed AP among 21 systems in seven of the 12 held-out species (Fig. 4a). It ranked second in the other five. OmegaRNA-base led in two species and ERNIE-RNA with matching led in three.

**Fig. 4.**
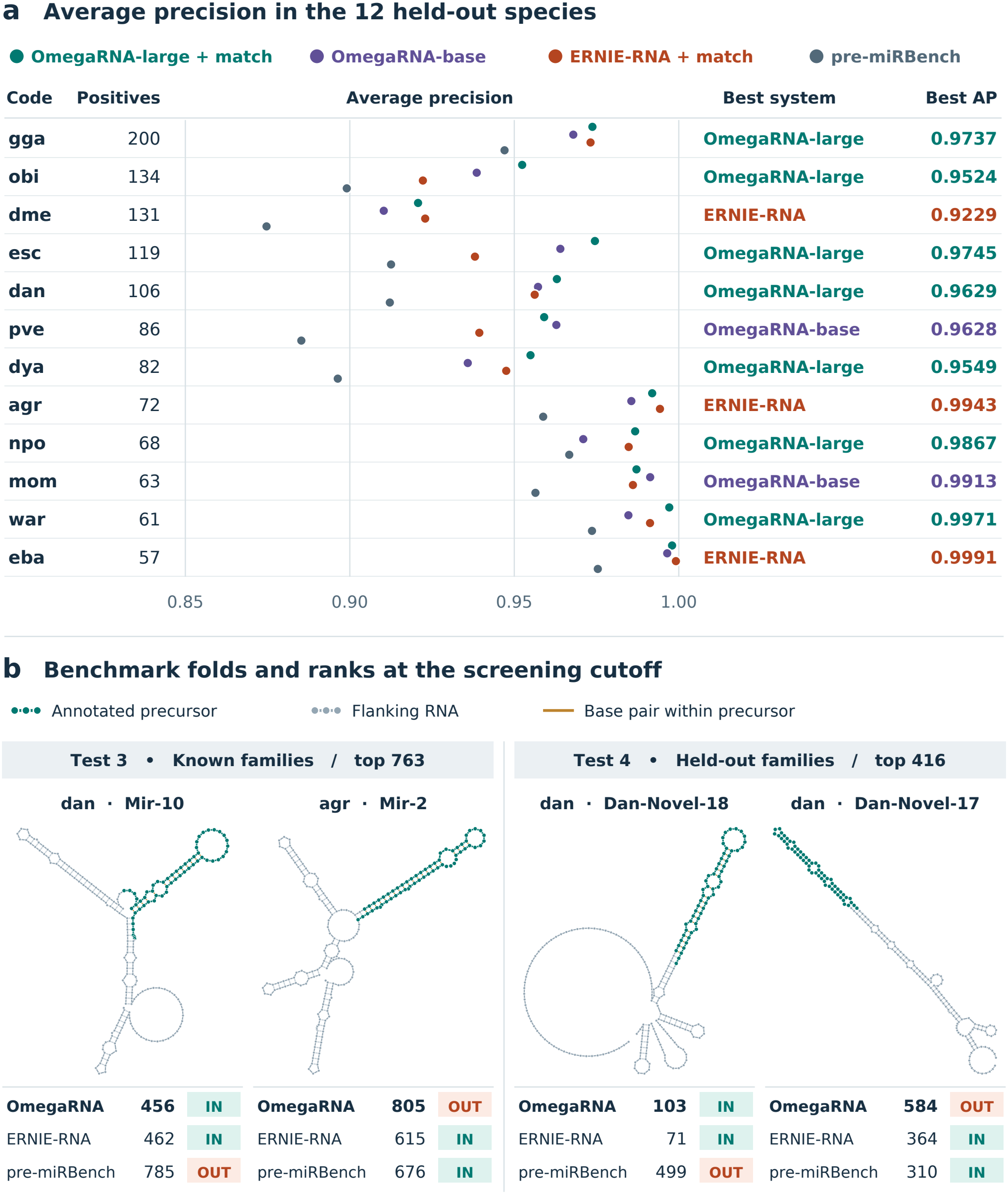
OmegaRNA-large with sequence matching ranks first in seven held-out species. **a**, Average precision (AP) by species, pooling tests 3 and 4. Points show the three systems that led in at least one species and the pre-miRBench reference. The right columns report the best of 21 systems using unrounded AP. **b**, Benchmark secondary structures of four 200-nucleotide windows, labelled by species code and family. Teal marks the annotated precursor. Ranks start at 1 within each test. IN and OUT indicate whether the window fell within the screening budget. OmegaRNA denotes OmegaRNA-large. Both OmegaRNA-large and ERNIE-RNA use sequence matching.

OmegaRNA-large exceeded ERNIE-RNA in nine species and the released pre-miRBench reference in all 12. At fixed predictions, omitting one held-out species at a time gave test 4 AP differences of 0.0238 to 0.0378 in favour of OmegaRNA-large. Omitting one of the 68 test species at a time gave four-test mean differences of 0.0032 to 0.0066.

When we retained the top 763 windows in test 3 and the top 416 in test 4, OmegaRNA-large recovered 1,090 of 1,179 annotated precursors, ERNIE-RNA recovered 1,074 and pre-miRBench recovered 1,021. OmegaRNA-large recovered 100 precursors that pre-miRBench missed (49 in test 3 and 51 in test 4). Conversely, pre-miRBench recovered 31 that OmegaRNA-large missed (15 and 16, respectively). Figure 4b illustrates one example in each direction per test. ERNIE-RNA recovered all four.

### K. External validation on eight species outside the benchmark

We assembled 1,837 genomic windows from eight additional species, including 167 annotated precursors from 147 families, under a design fixed before the checkpoints were applied to it (Methods). Both the species and families were absent from all v4 partitions. We retained benchmark scores for the original ensembles but lacked the fitted weights needed to score new windows. We therefore evaluated the models trained with localisation supervision, repeating that training so that all five matched pairs were available, with no further training, threshold tuning or sequence matching. The repeated runs reproduced the archived benchmark scores of the original five pairs exactly.

OmegaRNA-large achieved the higher pooled AP in every one of the five pairs, by 0.0278 to 0.0493 (Fig. 6). The mean difference was 0.0344, with a 95% interval across pairs of 0.0234 to 0.0454; resampling species as well as pairs gave 0.0161 to 0.0593. Four of the five OmegaRNA-large fits exceeded every ERNIE-RNA fit; the two ranges, 0.9051 to 0.9572 and 0.8773 to 0.9079, overlap only at their extremes. Averaging the five fits within each encoder gave 0.9615 and 0.9190. In the first pair, which the figure and the per-species analysis use, OmegaRNA-large scored higher in six species and ERNIE-RNA in one, the two tying in the species with a single positive, and omitting each species in turn gave differences of 0.0420 to 0.0599 (Fig. 5).

**Fig. 5.**
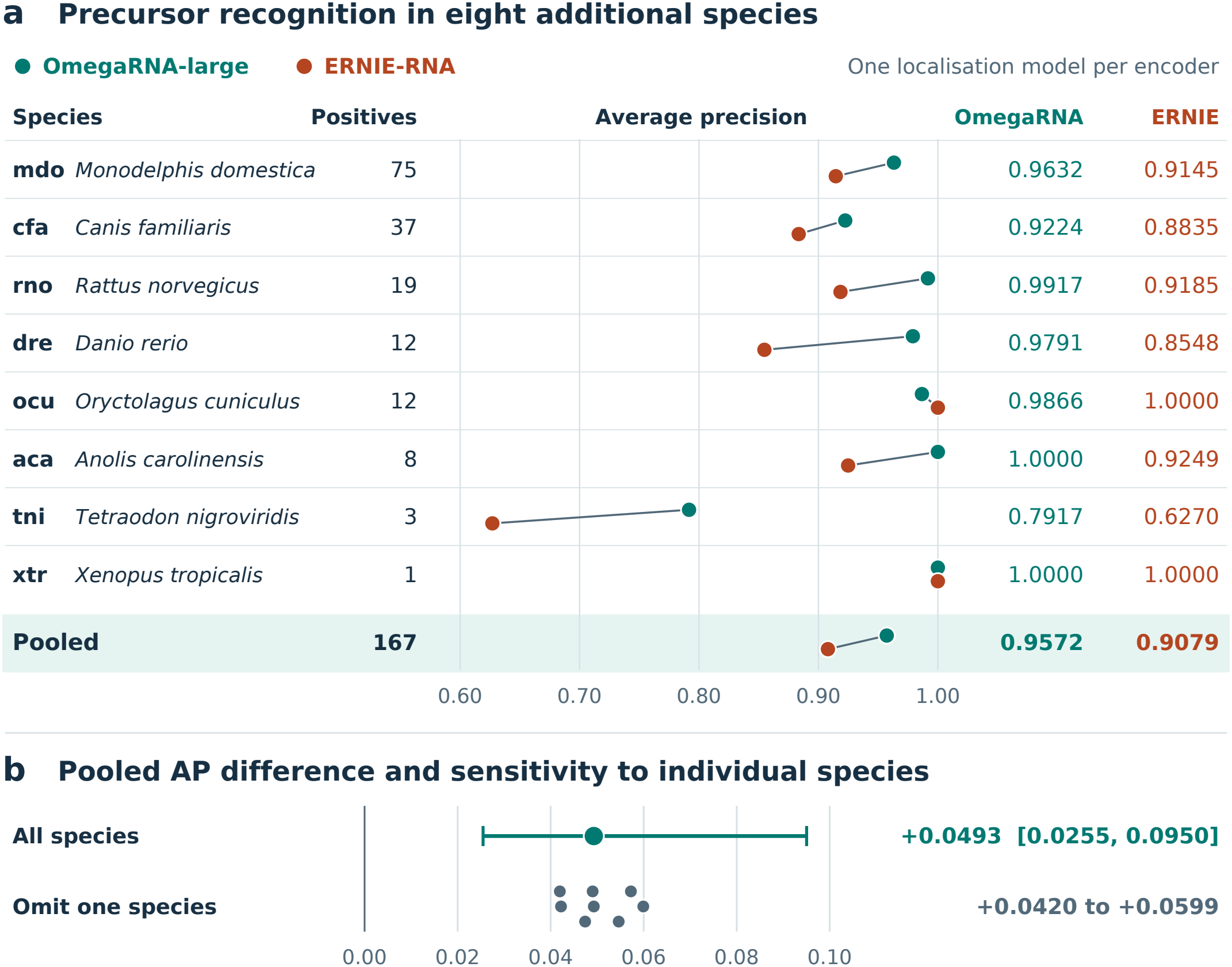
Individual localisation models on species and families outside pre-miRBench. **a**, Average precision (AP) by species and across all 1,837 windows. Each annotated precursor was paired with ten nearby unannotated controls. The models are the first pair from the localisation experiment, distinct from the ensembles in Fig. 2. **b**, Pooled AP for OmegaRNA-large minus that for ERNIE-RNA. The interval spans the 2.5th to 97.5th percentiles of 20,000 paired species resamples at fixed weights. Grey points show the eight pooled differences after excluding one species at a time. Vertical offsets separate nearby points.

**Fig. 6.**
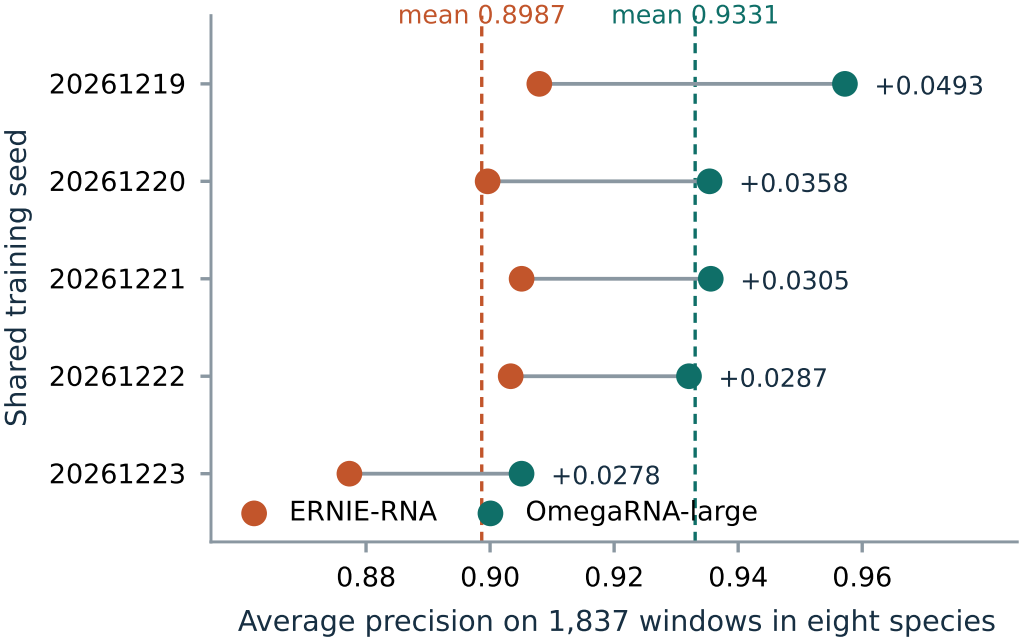
The additional-species panel across five matched localisation pairs. Pooled average precision over all 1,837 windows of the eight-species panel. Each line joins the two encoders trained from the same seed with identical examples, batch order and optimisation settings; the label gives the paired difference. Dashed lines mark the mean of the five fits for each encoder. OmegaRNA-large leads in every pair, by 0.0278 to 0.0493, with a mean difference of 0.0344 and a 95% interval across pairs of +0.0234 to +0.0454; resampling species as well as pairs gives +0.0161 to +0.0593. Four of the five OmegaRNA-large fits exceed every ERNIE-RNA fit.

The first pair scored 0.8450 and 0.8351 on v4 test 4, respectively, and their ordering reversed across the four-test mean (0.9267 and 0.9409), where ERNIE-RNA led in all five pairs. The panel therefore separates the two encoders in the opposite direction to the benchmark mean under the same supervision. The external panel used nearby genomic controls, so its absolute AP values are not directly comparable with the benchmark scores.

### L. Transfer of frozen encoders to RNA families and rice precursors

We tested frozen encoders on a balanced panel of 520 non-coding RNAs from 13 BEACON families [23] and on 392 rice precursor candidates [24]. Plant precursors follow different annotation criteria from the animal cohorts above [25]. With the original ridge classifier, OmegaRNA-large had the highest family accuracy among six encoders (91.73% versus 86.54% for ERNIE-RNA). OmegaRNA-large correctly classified 48 of the 69 records on which only one encoder was correct. The gain was 5.19 percentage points (95% interval, 2.3 to 8.3) and remained 4.9 points after excluding exact 25-mer matches to training or validation records. On rice, AP was 0.9769 for OmegaRNA-large, 0.9826 for ERNIE-RNA and 0.9878 for RiNALMo mega.

In a subsequent analysis we replaced the ridge classifier with a support vector machine using the same frozen representations. Family accuracy was 86.15% for OmegaRNA-large and 87.31% for ERNIE-RNA. On rice, OmegaRNA-large improved to 0.9788 AP and remained below ERNIE-RNA (0.9834) and RiNALMo mega (0.9873). The family ranking therefore depended on the classifier.

## IV. Discussion

For microRNA families absent from supervised training, the ranking of the two encoders depended on which species were held out. OmegaRNA-large led ERNIE-RNA when both species and families were withheld, and ERNIE-RNA led in familiar species. The test 4 ranking persisted with equal numbers of full and adapter fits and after omission of each species. All ten adjusted intervals in Fig. 2a included zero. These data leave the magnitude and direction of the population differences uncertain. No window in either test matched the training index, so the 22-base lookup cannot explain these differences. Only 11 families were common to tests 2 and 4. Differences in family composition could therefore also contribute to the reversal.

Sequence matching improved recognition of conserved families in both familiar and new species. With matching, OmegaRNA-large ranked first on the four-test mean, but the interval for its difference from ERNIE-RNA included zero. On the four-test benchmark mean, ERNIE-RNA led under localisation supervision. That experiment changed supervision, batch size, encoder dropout and training duration together, so we cannot attribute its outcome to boundary supervision alone. The additional animal panel tests transfer of the two localisation models. OmegaRNA-large ranked higher on this panel, but differences in model training and control selection preclude direct replication of the ensemble comparison. Almost half of the positive loci came from one species. The new panel shares the benchmark annotation source and cannot establish generalisation to independent annotation practices or exclusion from pretraining.

The distinction between counting loci and counting families was clearest for new families in familiar species. ERNIE-RNA ranked first on average precision and locus recall in this test, but OmegaRNA-large ranked first on mean family recall. The earlier analysis of five individual fits per encoder gave the released pre-miRBench predictor the highest family recall of those three systems. The final ensemble exceeded that reference by 2.92 percentage points, with an interval spanning zero (−6.15 to 11.89).

This result follows from the distribution of the benchmark positives and the allocation of errors across families. Per-locus recall estimates the probability of recovering a randomly chosen positive window in the benchmark. Mean family recall first selects a family uniformly and then selects a positive within that family. The latter gives greater influence to small families, for which a single missed locus can determine the family estimate. In the individual-fit analysis, the difference between encoders persisted after excluding singleton families and narrowed as the candidate budget increased. Neither measure directly estimates how many previously unknown families a genome-wide search would discover.

On pre-miRBench v4, ERNIE-RNA had higher mean AP than OmegaRNA-large with sequence-only adapters. Under full fine-tuning on the same benchmark, the point estimate favoured OmegaRNA-large, with a run interval spanning zero. The two protocols jointly change the number of trainable parameters, classifier, learning rates and use of predicted folds. These comparisons cannot isolate the contribution of the pairing objective. The matched pretraining comparison used the smaller model for 13,050 updates, 6.5% of the full budget. A causal estimate for OmegaRNA-large would require a comparison at the same scale, training budget and masking schedule. Differences in masking history also complicate attribution of the base–large contrast to model size.

The benchmark test results were available during development. The joint holdout and family analyses are exploratory. Repeated adaptations share pretrained checkpoints. The human catalogue measures agreement with an existing annotation process, which may favour well-characterised families. Our screen for sequence overlap covers only the OmegaRNA source collection. Even complete coverage of a window by overlapping 25-mers cannot establish that the intact window was sampled during pretraining. The earlier v3 release shares genomes and annotations with v4, limiting its value as independent validation. A separate generative comparison with GenerRNA, made earlier on OmegaRNA-base, bears on sequence design rather than on precursor recognition and supports none of the claims made here. We reconstructed record identifiers from input order and verified the archived labels against the release. The assignment of family labels therefore depends on preservation of the scoring order.

ERNIE-RNA led on human catalogue classification and had higher point estimates for rice precursor recognition with both classifiers. OmegaRNA-large led on the BEACON family panel with a ridge classifier, but this advantage disappeared with a nonlinear classifier. These comparisons evaluate particular combinations of encoder, adaptation and task. Our group conducted the BEACON and rice analyses, and their intervals cover test sampling alone.

## V. Conclusion

OmegaRNA couples masked-nucleotide prediction with a pairing-state objective applied at every labelled position. Across 21 systems scored on identical windows of pre-miRBench v4, OmegaRNA-large is the only one ranked first on mean average precision, on recall across loci and on recall across families, and its lead is largest where neither the species nor the family was seen in supervised training. The advantage reproduces on eight further species across five matched training pairs. Because the two recall measures rank the same systems differently, we recommend reporting both whenever screening capacity, rather than annotation count, sets what a laboratory can follow up.

### Model and Data Availability

The trained OmegaRNA models are provided free of charge to researchers and scientists as an open research product through https://oncomega.app. We will release, on acceptance, a reference implementation that loads the released models and reproduces the scoring procedure reported here.

The pre-miRBench v4 dataset, partitions and released predictions are available from Zenodo [16] (https://doi.org/10.5281/zenodo.24731120). The earlier v3.2 release is also archived [21] (https://doi.org/10.5281/zenodo.23983836). The pretraining source is RNAcentral release 28 [19] (https://rnacentral.org). The human catalogue uses miRBase v23.1 [17] (https://www.mirbase.org) and MirGeneDB 3.0 [18] (https://mirgenedb.org). The external animal panel uses MirGeneDB 3.0 precursor sequences and BED coordinates (https://mirgenedb.org/download) and reference sequences from the UCSC Genome Browser (https://api.genome.ucsc.edu/). The other external datasets are the BEACON non-coding RNA family task [23], taken from a versioned public mirror of its splits (https://huggingface.co/datasets/jiahaozhang2003/beacon-noncoding-rna-family, revision 9e00903b), and the rice precursor set of PlantMirP-Rice [24], taken from the riceMirP repository (https://github.com/yygen89/riceMirP, revision 452f917a). Derived labels, group assignments, per-window model scores and out-of-fold predictions are not distributed with this article and are available from the corresponding author on reasonable request. Third-party model weights are distributed by the developers of ERNIE-RNA (https://github.com/Bruce-ywj/ERNIE-RNA), RiNALMo (https://github.com/lbcb-sci/RiNALMo), RNA-FM (https://github.com/ml4bio/RNA-FM) and structRFM (https://github.com/heqin-zhu/structRFM).

## Acknowledgements

We thank the Barcelona Supercomputing Center and its AI Factory for access to MareNostrum5, where OmegaRNA-base was pretrained, and OVHcloud, whose Startup Program provided the AI Training compute on which OmegaRNA-large was pretrained and on which the benchmark, localisation and paired-window experiments were run. Neither organisation took part in the design of the study, the analysis or the decision to publish. We performed the additional score aggregation and support vector machine analyses locally.

